# TAX1BP1 is required for effective mitophagy

**DOI:** 10.64898/2026.12.07.770748

**Authors:** Charlotte L. Collier, Miranda C. Brown, David A. Tumbarello

**Affiliations:** School of Biological Sciences, Life Science Building 85, University of Southampton, Highfield Campus, Southampton, SO17 1BJ, United Kingdom

**Keywords:** mitochondria, membrane trafficking, lysosome, vesicle transport, mitochondrial quality control, Parkinson’s

## Abstract

Mitochondria are particularly prone to oxidative damage, necessitating their repair or removal to ensure cell homeostasis and prevent cell death. As a result, mitochondrial integrity is maintained through multiple layers of mitochondrial quality control. One of the predominant mechanisms of whole mitochondrial turnover is the selective recognition of damaged mitochondria by autophagy receptors that mediate mitophagosome formation and degradation. There exists multiple autophagy receptors encoded in the human genome, with each to likely have unique contributions to the mitophagic process, despite their ability to compensate for each other to some degree. Herein, we identify the autophagy receptor TAX1BP1, which is highly related to another known mitophagy receptor NDP52, to be required for efficient mitophagy. Our data indicate that TAX1BP1 is significantly recruited to damaged mitochondria, which is enhanced when autophagosome formation is blocked. In addition, cells lacking TAX1BP1 have defects in whole mitochondrial clearance following chemical induced damage and exhibit an elevation in phospho-Serine 65 ubiquitin at steady state which suggests a disruption of PINK1-Parkin dependent mitophagic flux. This disruption may lead to elevated levels of mitochondrial damage, evidenced by the altered mitochondrial network in TAX1BP1 KO cells. Finally, loss of TAX1BP1 results in alterations in LC3 dynamics and a defect in LC3 recruitment to damaged mitochondria. Collectively these data indicate that TAX1BP1 is likely an essential autophagy receptor during mitophagy and its loss may result in an accumulation of damaged mitochondria due to an inability of efficient mitophagosome formation.

## Introduction

Mitochondria are multifunctional organelles, not only acting as one of the primary sources of ATP but also coordinating numerous other homeostatic processes such as lipid balance, metabolic control, programmed cell death, and organelle communication (1). Due to their highly energetic processes, mitochondria are prone to excessive stress during ageing which results in the production of potential harmful reactive oxygen species which can result in their damage and functional inefficiency. To combat this, the cell employs several methods to cope with this stress-induced damage, with pathway selectivity influenced by the extent of damage, its sub-organelle origin, and the type of cargo.

Mitophagy is the selective degradation of whole mitochondria by autophagy, which requires either ubiquitin-dependent or -independent mechanisms. One of the predominant pathways is the ubiquitin-dependent mechanism requiring the activity of the Parkinson’s associated genes, PINK1 and Parkin (2, 3). Depolarisation of the mitochondrial membrane resulting from damage accretion leads to the stabilisation and accumulation of the serine/threonine kinase PINK1 on the outer surface of the mitochondria, which triggers the recruitment and activation of the E3 ubiquitin ligase Parkin. During this process, PINK1’s phosphorylation of both Parkin and ubiquitin at Serine 65 are required for Parkin’s full activity which results in the ubiquitylation of mitochondrial associated cargo (4, 5). These poly-ubiquitin tags are then recognised by a myriad of autophagy receptors which are involved in selectively directing the growing autophagosome around the damaged mitochondria, subsequently required for trafficking cargo to the lysosome for turnover (6). Previous reports have indicated that NDP52 and Optineurin are the predominant Parkin-dependent mitophagy receptors, with smaller contributions from others, such as TAX1BP1 (7, 8). However, due to their functional similarity and the high redundancy of various autophagy receptors across the proteome, insights into their individual contributions to mitophagy are complex and controversial.

TAX1BP1, a paralog of NDP52, was originally discovered to be associated with regulating IL-1 signalling (9) and later identified as an adaptor to modulate signalling through TBK1 and NFkB mediated pathways (10, 11). Besides acting as a signal regulator, TAX1BP1 also functions as an autophagy receptor suggested to be selectively required for aggrephagy of stress-induced protein aggregates and xenophagy of Salmonella typhimurium (12, 13). Structurally, TAX1BP1 is comprised of coiled-coil dimerisation motifs, two conserved zinc finger ubiquitin binding domains and an LC3 interaction region which allow it to link poly-ubiquitylated cargo to the growing autophagosome facilitating cargo identification and capture (13). TAX1BP1 is functionally highly related to its paralog NDP52, although each may recognise specific LC3 or polyubiquitin species, which defines their possible non-redundant functions during autophagy (13, 14). Although TAX1BP1 has been suggested to have only a minor, supporting role in Parkin-dependent mitophagy, it is capable of rescuing mitophagy when expressed in an autophagy receptor null background (15), suggesting some level of functional redundancy between autophagy receptors. TAX1BP1 has also recently been shown to act as a recognition receptor for the microautophagy- or golgiphagy-dependent regulation of STING which subsequently controls inflammatory signalling (16), again indicating autophagy receptors may have defined functions to mediate cargo selective turnover to balance cell homeostasis.

In this study, we aimed to resolve whether the autophagy receptor TAX1BP1 plays a essential role in mitophagy when compared to other known autophagy receptors identified to play a dominant role in mitophagy. Our investigation revealed TAX1BP1 to be actively recruited to damaged mitochondria and is required for autophagosomal capture of damaged mitochondria to facilitate mitophagy. Our findings suggest that there may be a temporal dependent cooperation of individual autophagy receptors to facilitate the mitophagic pathway, with TAX1BP1 having an essential function during this process.

## Materials and Methods

### Antibodies and Reagents

Bafilomycin A1 (ACROS Organics, A0360555) was used at 100 nM, Antimycin A at 5 µM (Merck, A8674), and oligomycin at 10 mM (Merck, 495455). The following antibodies were used in this study: TAX1BP1 (Merck, HPA024432; RRID:AB_1857783), TAX1BP1 (Proteintech, 14424-1-AP; RRID:AB_2198921), optineurin (Proteintech, 10837-1-AP; RRID:AB_2156665), p62 (Proteintech, 18420-1-AP; RRID:AB_10694431), LC3 mouse monoclonal (MBL;M152-3; RRID:AB_1279144), LC3 rabbit polyclonal (Novus Biologicals, NB100-2220; RRID:AB_578334), MTCO2 (Abcam, ab110258; RRID:AB_10887758), Tom20 (Abcam, Ab78547; RRID:AB_2043078), Atg5 (Cell Signalling Technology, 2630S; RRID:AB_2062340), cytochrome C (BioLegend, 612302; RRID:AB_315775), mitofusin-2 (Cell Signalling Technology, 9482; RRID:AB_2716838), actin (Proteintech, 66009-1-Ig; RRID:AB_2883475), and phospho-serine 65 Ubiquitin (Millipore, ABS1513-I; RRID:AB_2858191).

### CRISPR-Cas9 gene editing

CRISPR-Cas9 gRNA oligonucleotides against human Atg5 exon 2 (AAGATGTGCTTCGAGATGTG), p62 exon 1 (TATGGCGTCGCTCACCGTGA), optineurin exon 5 (GATTTGAGGAGCTTTCGGCC), and tax1bp1 exon 2 (TTGCAGACTTCCAACTTTGC) were designed using Benchling and produced by Merck. For each oligonucleotide CACC and AAAC were added on the respective forward and reverse strands as overhangs and if a G was lacking in the first 5’ position of the gRNA this was added. These were ligated into the pLentiCRISPRv1 (Addgene) via the BsmBI restriction site and transformed into stbl3 competent bacteria (Fisher Scientific). Viable clones were miniprepped and purified plasmids with successful ligation of appropriate gRNAs were confirmed by sequencing with a U6 forward primer (ACTATCATATGCTTACCGTAAC) (Eurofins).

### Cell culture and Lentivirus production

HEK293T cells (RRID:CVCL_0063) were cultured in DMEM containing glutamine (Merck, D6429), 10% FBS (A5256701, Gibco), and 1% penicillin/streptomycin (15140122, Gibco). SH-SY5Y cells (RRID:CVCL_0019) were cultured in DMEM/Nutrient Mixture F12 media (50:50) containing glutamine (11320074, Gibco), 10% FBS, 1% non-essential amino acids (11140050, Gibco), and 1% penicillin/streptomycin.

For production of Lentivirus, HEK293T cells were first plated in 6-well dishes at confluency. The following day they were transfected using 5 µl PEI along with pMD2.G (a gift from Didier Trono; Addgene #12259; RRID:Addgene 12259), psPAX2 (a gift from Didier Trono; Addgene #12260; RRID:Addgene 12260), and pLentiCRISPRv1 plasmids at a ratio of 1:2:4, respectively totalling 2.6 µg DNA. After 24 hours in transfection media, cells were washed and incubated with 1 ml complete growth media per well for 24 hours. 24 hours late, viral supernatant was collected for use. Viral supernatants were collected 48 and 72 hour post-transfection. SH-SY5Y cells were transduced with 1 ml of 0.45 µm filtered viral supernatant with the addition of 5 µg/ml polybrene (1076889, Merck). Cells were incubated 24 hours, followed by a wash and then subsequently incubated with SH-SY5Y growth media containing 1.5 µg/ml puromycin (BP2956-100, Fisher Scientific UK). Cells were puromycin selected for 48 hours, prior to incubation with normal growth media and recovery before screening by Western blot.

### Western Blot

Cell lysates were harvested either directly in 1x SDS-sample buffer (62.5 mM Tris-HCl pH 6.8, 2% SDS, 2.5% β-mercaptoethanol, 10% glycerol, 0.05% bromophenol blue) or in RIPA lysis buffer [10 mM Tris-HCl pH7.4, 150 mM NaCl, 1% Triton X-100, 0.1 % SDS, 1% DOC, 5 mM EDTA, 1x Protease inhibitor cocktail (Merck; 04693159001)]. Samples prepared in 1x SDS-Sample buffer were directly boiled for 5 minutes, set on ice for 2 minutes, and run on Tris-glycine SDS-PAGE. Samples prepared in RIPA lysis buffer were clarified by centrifuge at 14,000 rpm, 10 minutes at 4°C. Supernatant was collected and BCA protein assay was performed followed by loading of 25 µg of protein run/lane. Proteins were separated on 10-15% SDS-PAGE and run alongside PageRuler Plus prestained molecular weight marker (Fisher Scientific; 11832124). Following this, resolved proteins were transferred to Immobilon-FL PVDF (Merck; IPFL00005) for 1 hour at 350 mA in cold Tris-glycine based buffer. PVDF membranes were blocked in either 5% milk or 3% BSA in Tris buffered saline (TBS) for 30 minutes at room temperature. Membranes were incubated overnight at 4°C with primary antibody in blocking solution followed by 4x, 10 minute washing in TBS with 0.01% Tween-20 (TBS-T). IRDye® 800 or IRDye® 680 anti-rabbit or -mouse secondary antibodies (LICORbio) were used at 1:5000 and membranes were incubated for 1 hour, washed 3x, 10 minutes in TBS-T and 2x wash in TBS only. Membranes were then imaged on a LiCOR Odyssey and processed with ImageJ software.

### Immunofluorescence Microscopy

Cells were plated on 22×22 mm or 13 mm round glass coverslips in 6- or 12-well cell culture dishes. Cells were allowed to adhere for 24 hours prior to experimental manipulation and fixation. To process cells for immunofluorescence microscopy, first they were washed 1x with PBS, prior to fixation with 4% formaldehyde (Park Scientific, 04018-1) in PBS for 20 minutes at room temperature. Cells were washed for 10 minutes in PBS prior to permeabilisation with 0.1% Triton-X 100 in PBS. Cells were then washed in PBS for 10 minutes and subsequently blocked in PBS with 1% BSA for 30 minutes at room temperature. Primary antibodies were diluted in PBS with 1% BSA, applied to coverslips, and incubated for 1.5 hours at room temperature. Coverslips were then washed in PBS for 10 minutes prior to incubation with secondary antibodies. AlexaFluor 488, 568, or 647 goat anti-rabbit IgG (highly cross-absorbed) antibodies were diluted to 1:500 in PBS with 1% BSA and incubated for 45 minutes at room temperature. Additionally, Hoechst stain (1:10,000) was included at this stage to label nuclei. Coverslips were then washed in PBS for 10 minutes, rinsed in dH_2_0, and mounted on frosted glass microscope slides with Fluorsave (Merck; 345789). Imaging was performed on a Zeiss Axioplan microscope with a 63X oil immersion objective or an Olympus IX83 inverted fluorescence microscope with a 100X or 63X oil immersion objective. Images were processed and analysed using ImageJ software.

To evaluate LC3 colocalisation with TOM20 labelled mitochondria, background was subtracted from the single channel, monochrome images of the mitochondrial marker TOM20 (rolling ball radius: 30.0 pixels) and then transformed to binary images. Single channel, monochrome LC3 images were transformed to binary by first subtracting background (rolling ball radius: 30.0 pixels) and then setting a threshold manually for each field of view to highlight LC3 puncta. Pearson’s correlation coefficient was utilised to assess the level of mitochondria colocalising with LC3. 2-4 fields of view were analysed for each individual experiment and a two-way ANOVA with Tukey’s post-hoc analysis applied for assessing statistical significance.

To assess LC3 puncta size, individual LC3 puncta pixel area was quantified by performing particle analysis in ImageJ® software. Background was subtracted (rolling ball radius: 30.0 pixels) and monochrome immunofluorescence images were transformed to binary by setting a threshold range manually. Watershed separation was performed to separate overlapping objects. A single cell was then selected using the freehand tool to draw around the outline of this cell and added to the ROI manager. Analyse particle command was used to measure particle area.

### Mitochondrial Morphology

Images were captured from SH-SY5Y wild-type (empty vector control) and TAX1BP1 KO cells following immunostaining for cytochrome C to enable visualisation of the mitochondrial network. Cytochrome C was detected using an Alexa Fluor 568-conjugated secondary antibody and the nucleus was detected using Hoechst to enable normalisation to cell number. For each biological replicate, 10 cells per each group were quantified over 5 independent experiments (total 50 cells/group). For each image, cells were drawn around manually and isolated using the ‘Duplicate’ function. The cytochrome C channel was isolated and converted to 8-bit for processing. ‘Subtract background’ with rolling ball set to 20 was used to remove background fluorescence and ‘enhance local contrast’ was used to increase contrast of the structure against the background. Auto local threshold ‘Bernsen’ was used and ‘Despeckle’ to remove outliers (radius 0.5) was used to create an accurate threshold of mitochondria versus the background. Analyse particles function was used to determine specific parameters to inform the form factor for each mitochondrial network, and ‘Skeletonise’ and ‘analyse skeleton (2D/3D)’ were used to determine the number of branches. Form factor was calculated using the measurements recorded via these functions, (perimeter2)/(4π·surface area) and this value is an assessment of mitochondrial complexity.

### Mitochondrial Fractionation

Mitochondria were fractionated using a Mitochondrial Isolation kit (ab110170, Abcam) according to the manufacturer’s instructions. Briefly, cells were washed with ice cold PBS prior to addition of 500 µl of PBS to 10 cm TC plates (3 plates per experimental group). Cells were scraped into a 1.5 mL microfuge tube and centrifuged at 1000xg for 5 minutes at 4°C. The pellet was freeze-thawed using dry ice, resuspended in reagent A at concentration of 5 mg/mL, and incubated on ice for 10 minutes. The cell fraction were then put through a dounce homogeniser for 30 strokes and centrifuged at 1000xg for 5 minutes at 4°C. The supernatant was kept and the pellet was resuspended in reagent B at a concentration of 5 mg/ml. This was again put through a dounce homogeniser and the supernatants were pooled together. The combined supernatants were centrifuged at 12,000xg for 15 minutes at 4°C. This supernatant was labelled as the cytosolic fraction. The pellet was resuspended in 500 µl of reagent C and labelled as the mitochondrial fraction. The appropriate amount of 1x protease inhibitor cocktail was added and each fraction was stored at -80°C.

### ATP Assay

SH-SY5Y cells were plated in 96-well plates at a density of 40,000 cells per well in replicate wells for each condition. Replicate plates were used to allow for measurement of both ATP production and total protein. Following an overnight recovery, cells were washed twice and replenished with 100 μL DMEM without glucose (ThermoFisher ScientificTM, 11966025) supplemented with 10 mM galactose, 1% NEAA, 10% dialysed FBS (Sigma Aldrich, F0392), 50 units/mL Penicillin and 50 μg/mL Streptomycin or with normal growth media containing glucose, in the absence or presence of 10 μM Oligomycin. One well contained galactose media only as a negative control. Cells were incubated at 37°C for 2 hours prior to harvesting for ATP production using the Mitochondrial ToxGlo Assay (Promega, G8000) or for protein using a BCA assay.

For measuring total protein, media was removed from one plate, and the cells washed once with ice cold PBS. 25 μL of RIPA lysis buffer was added to each well and the plate incubated on ice for 5-10 min. A BCA protein assay (Fisher Scientific) was applied alongside a BSA standard. The absorbance was then read at 562 nm using the POLARstar Omega plate reader (BMG Labtech). The average absorbance value for buffer only wells was subtracted from the experimental and standard curve readings. The standard curve was used to determine protein concentration. The absolute amount of protein was calculated based on 25 μL total volume of lysate.

For measuring ATP, media was removed from one plate and 100 μL ATP detection reagent added to each well. Samples were transferred to a white 96-well plate and luminescence measured on the Promega GloMax® Multi + detection system. A background subtraction was performed (media only) on these values and normalised against the total protein content, as measured by the BCA assay, to calculate normalised ATP levels (RLU/μg). Results represent replicate readings across three independent experiments for each condition.

## Results

### TAX1BP1 is preferentially recruited to damaged mitochondria, which is amplified following Atg5 loss

There is limited clarity on the individual requirement for different autophagy receptors during mitophagy in the context of physiological levels of Parkin. In particular, previous reports comparing the functional contributions of autophagy receptors have suggested a limited role for TAX1BP1 during mitophagy (7), although this prior study was performed in a non-physiological Parkin overexpression cell model. Due to the high overlap of domain structure, preferential binding for distinct ubiquitin chain types, and partial redundancy of individual autophagy receptors during mitophagy (6, 7, 13), use of a Parkin overexpression system which overwhelms the ubiquitin-dependent pathway may bias individual autophagy receptor contributions. We therefore aimed to evaluate the requirement for TAX1BP1 during mitophagy using an SH-SY5Y model which expresses physiological levels of Parkin (21).

Initially we aimed to determine the extent of TAX1BP1 recruitment to mitochondria following stimulation of mitochondrial damage. To exploit this process, we took advantage of an Atg5 KO SH-SY5Y model, which demonstrates a complete loss of autophagosome formation (22). This allowed us to determine how much of TAX1BP1 is recruited following mitochondrial damage, without being influenced by their turnover. These data illustrated that in wild-type cells there is an induction of TAX1BP1 recruitment to mitochondria following Antimycin A/Oligomycin (AO)-induced damage, which is significantly enhanced where autophagy is inhibited by the loss of Atg5 (Figure 1 a-b). These data indicate that in Atg5 KO cells, more than 80% of cells exhibit TAX1BP1 localisation to mitochondria. When we evaluate one of the well known mitophagy receptors, optineurin (OPTN), the data indicates minimal localisation of endogenous optineurin to mitochondria in wild-type cells which is not enhanced to any extent if autophagy is inhibited as a result of Atg5 knockout (Figure 1 c-d). This is evidenced by less than 20% of cells exhibiting optineurin localisation to mitochondria, which isn’t substantially influenced by AO-induced mitochondrial damage. In comparison, when evaluating the autophagy receptor p62, the data indicates a greater level of p62 localisation to mitochondria, but this isn’t substantially impacted by AO-induced damage nor the loss of Atg5 (Figure 1 e-f).

**Figure 1.**
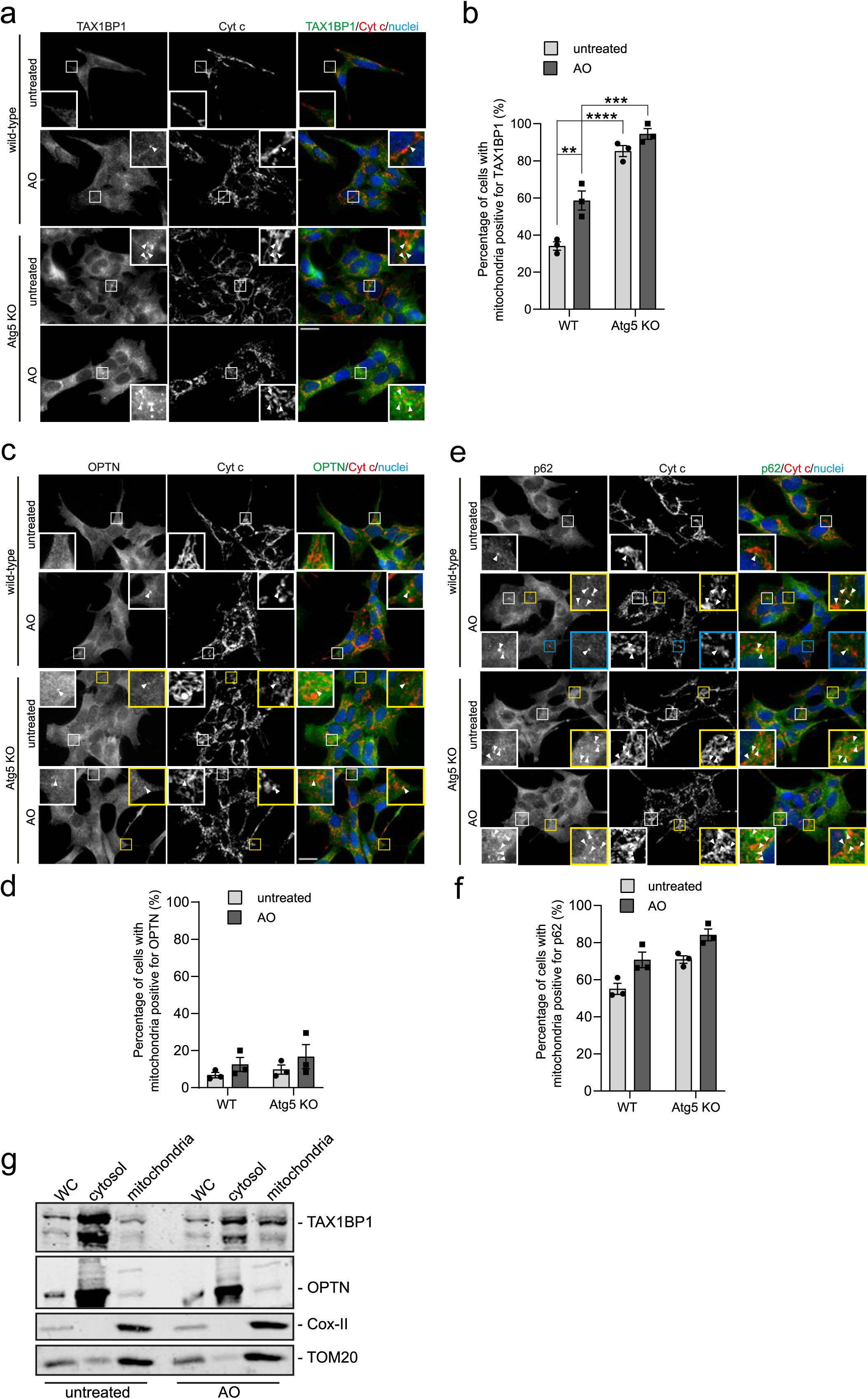
TAX1BP1 preferentially localises to mitochondria following autophagy inhibition. SH-SY5Y wild-type (empty vector control) or Atg5 KO cells were left untreated or treated with 5 µm Antimycin A and 10 µm oligomycin in combination (AO) for 2 hours before processing for Immunofluorescence microscopy. (a) Cells were immunostained for TAX1BP1 (green), cytochrome c (red), and nuclei labelled with Hoechst (blue). (b) The percentage of cells exhibiting mitochondria, marked by cytochrome C, colocalisation with TAX1BP1 was quantified. Data points represent each biological replicate (3 total) and the bar represents the mean. Error bars represent the SEM. (c) Cells were immunostained for p62 (green), cytochrome c (red), and nuclei labelled with Hoechst (blue). (d) The percentage of cells exhibiting mitochondria, marked by cytochrome c, colocalisation with optineurin was quantified. Data points represent each biological replicate (3 total) and the bar represents the mean. Error bars represent the SEM. (e) Cells were immunostained for p62 (green), cytochrome C (red), and nuclei labelled with Hoechst (blue). Arrowheads indicate regions of autophagy receptor recruitment to mitochondria marked by cytochrome c. Scale bar = 20 µm (f) The percentage of cells exhibiting mitochondria, marked by antibodies to cytochrome c, colocalisation with p62 was quantified. Data points represent each biological replicate (3 total) and the bar represents the mean. Error bars represent the SEM. In all cases, statistical significance was determined using a two-way ANOVA with Tukey’s multiple comparisons test. (g) SH-SY5Y cells either untreated or treated with AO for 2 hours were homogenised and processed for mitochondrial fractionation. Whole cell lysate, cytosolic, and mitochondrial fractions were then separated by SDS-PAGE and processed for Western blot against the indicated proteins.

To further assess the differences in TAX1BP1 recruitment in comparison to optineurin, we performed biochemical isolation of mitochondria to evaluate their individual partitioning to the mitochondrial fraction. These data revealed a significant increase in TAX1BP1 associated with the mitochondrial fraction following AO-induced damage, while minimal association of optineurin with mitochondria was observed at steady state which was not enhanced following AO-induced damage (Figure 1g). These data collectively indicate that TAX1BP1 may preferentially localise to damaged mitochondria to initiate mitophagy.

### Loss of TAX1BP1 inhibits damage-induced whole mitochondrial turnover

We next aimed to determine whether TAX1BP1 has a functional role during mitophagy, which is distinguishable from other comparative autophagy receptors. It has been previously suggested that loss of TAX1BP1 has a limited impact compared to the other primary mitophagy adaptors, NDP52 and OPTN (7), during the Parkin-dependent mitophagic process. In order to assess whether each are essential in the context of physiological levels of Parkin, we generated CRISPR-Cas9 knockout SH-SY5Y cell lines for TAX1BP1, p62, or OPTN, and validated their loss of protein by Western blot (Figure 2 a-c). We next aimed to determine the level of bulk turnover of mitochondria following AO-induced damage for 24 hours. We evaluated this by assessing the levels of Cox-II expression, which is used as a proxy for mitochondrial load. These data revealed that only the loss of TAX1BP1 significantly inhibited the turnover of whole mitochondria following AO-induced damage (Figure 2 a-d). In addition, the loss of TAX1BP1 had no effect on Parkin-dependent mitofusin-2 ubiquitination (23), indicated by the presence of the high molecular weight species following AO treatment (Figure 2 a), which suggests TAX1BP1 may have a function following initiation of Parkin-dependent mitophagy. We next aimed to advance this further by evaluating the level of ubiquitin phosphorylation at Serine 65 (pUb (S65)), which is essential for PINK1/Parkin-dependent mitophagy initiation (4). Our data indicates that loss of TAX1BP1 results in elevated pUb (S65) at steady state (Figure 2 e-f), indicating a potential accumulation due to impacts on autophagy progression. In contrast, there were no differences compared to wild-type in the ability of cells to induce pUb (S65) levels following AO-induced damage for 2 hours (Figure 2 e-f). Interestingly, TAX1BP1 KO cells exhibited alterations in mitochondrial morphology, evidenced by reduced branching and impacts on complexity shown by a decreased mitochondrial form factor (Supplementary Figure 1 a, b). However, these impacts on the mitochondrial network did not translate into any significant effects on ATP production (Figure 2 g). Together these data may suggest that loss of TAX1BP1 results in an increased propensity for mitochondria to accrue damage, supported by disorganisation of the mitochondrial network and elevated levels of markers of mitophagy induction. However, these effects may be secondary to impaired mitophagic flux resulting from the loss of TAX1BP1.

**Figure 2.**
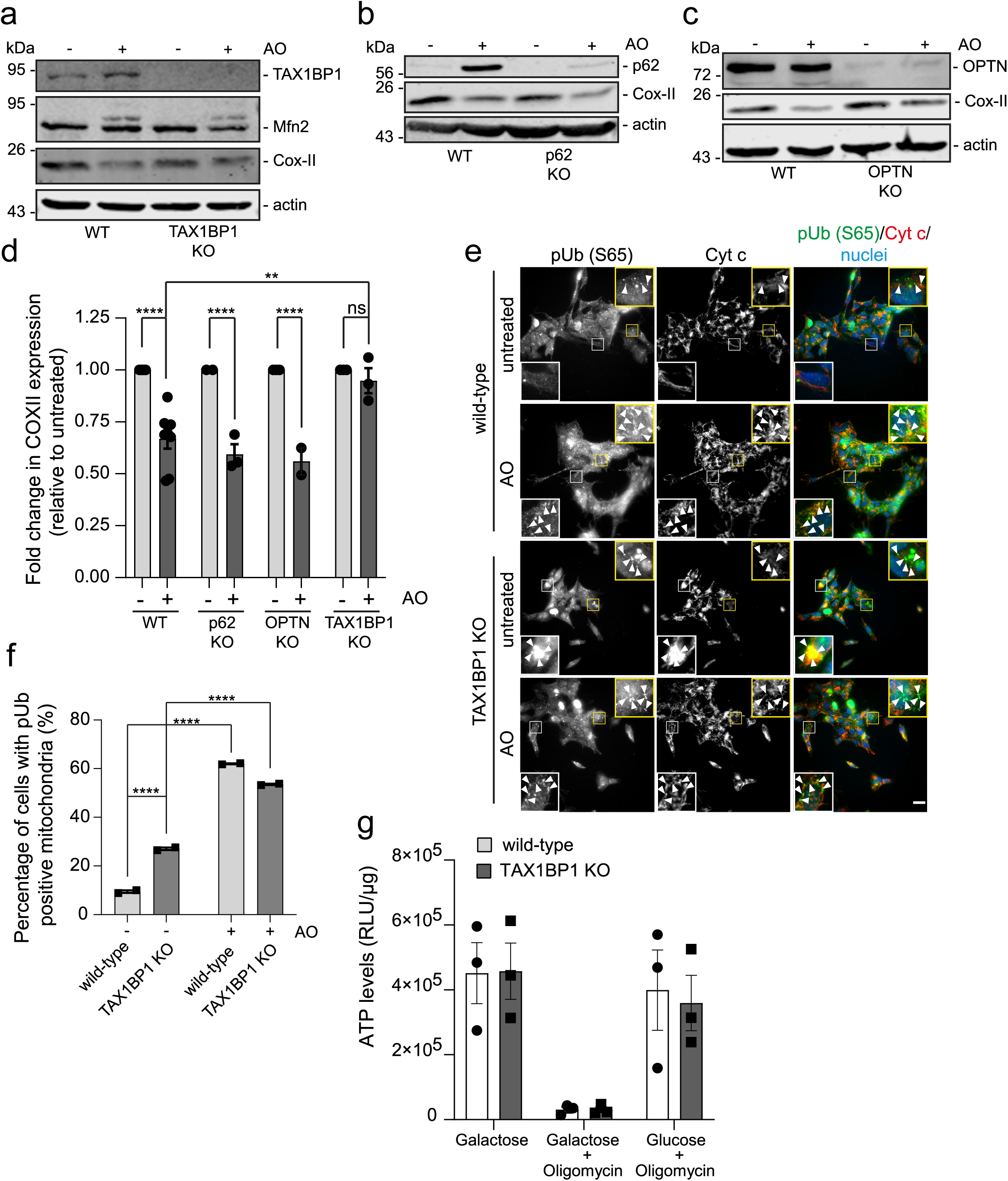
Loss of TAX1BP1 disrupts the turnover of damaged mitochondria. SH-SY5Y wild-type (Empty vector control), TAX1BP1 KO (a), p62 KO (b), or optineurin KO (c) cells were left untreated or treated with AO for 24 hours. Cell lysates were prepared for Western blot analysis against the indicated proteins. (d) Quantitation of Cox-II protein levels was performed, normalised to the actin loading control for each KO group and presented as the fold change following AO from their respective untreated control. Data points represent each biological replicate and the bar represents the mean. Errors bars represent the SEM. (e) SH-SY5Y wild-type or TAX1BP1 KO cells were left untreated or treated with AO for 2 hours prior to processing for immunofluorescence microscopy. Cells were immunostained for pUb S65 (green), cytochrome c (red), and nuclei labelled with Hoechst (blue). Arrowheads indicate regions of pUb S65 colocalisation with mitochondria marked by cytochrome c. Scale bar 20 µm. (f) The percentage of cells with pUb S65 localisation to mitochondria, marked by cytochrome c, was quantified. Data points represent the mean for each biological replicate (50-100 cells per replicate) and bars represent mean. Error bars represent SEM. (g) ATP levels were measured from SH-SY5Y wild-type and TAX1BP1 KO cells cultured in either media with Galactose only, Galactose + oligomycin, or Glucose + oligomycin for 2 hours prior to processing. Data is represented as ATP Relative Light Units (RLU) per µg of protein. Data points represent each biological replicate and bars represent the mean. Error bars represent SEM. Statistical significance was determined using a two-way ANOVA with Tukey’s multiple comparisons test. **p<0.01, ****p<0.0001.

### TAX1BP1 knockout cells exhibit altered autophagosome dynamics and decreased LC3 recruitment to damaged mitochondria

Thus far our data suggests that TAX1BP1 is recruited to damaged mitochondria and is required for their turnover, and its loss leads to an elevation in early PINK1/Parkin dependent mitophagic signals exhibited by high steady state levels of pUb (S65). Therefore, based on prior evidence suggesting its requirement for autophagosome recruitment to ubiquitylated Salmonella (24), we next aimed to evaluate LC3 lipidation and recruitment to damaged mitochondria. These data would provide insight into whether TAX1BP1 is not required for initiation, but rather for autophagosome recruitment essential for turnover of damaged mitochondria. We initially aimed to determine whether loss of TAX1BP1 impacted LC3 lipidation following AO-induced damage. We initially performed these assays in the presence of Bafilomycin A1 to limit turnover by the lysosome and evaluated the accumulation of LC3-II biochemically by Western blot. These data revealed that TAX1BP1 KO cells exhibited reduced LC3-II levels in the presence of AO and Bafilomycin A1 (Figure 3a). We performed further analysis in cells treated with AO only to eliminate the potential influence of Bafilomycin A1 capturing defects in steady state autophagy, which again indicates reduced levels of LC3-II in TAX1BP1 knockout cells over the time course of AO-induced damage (Supplementary Figure 2 a, b).

**Figure 3.**
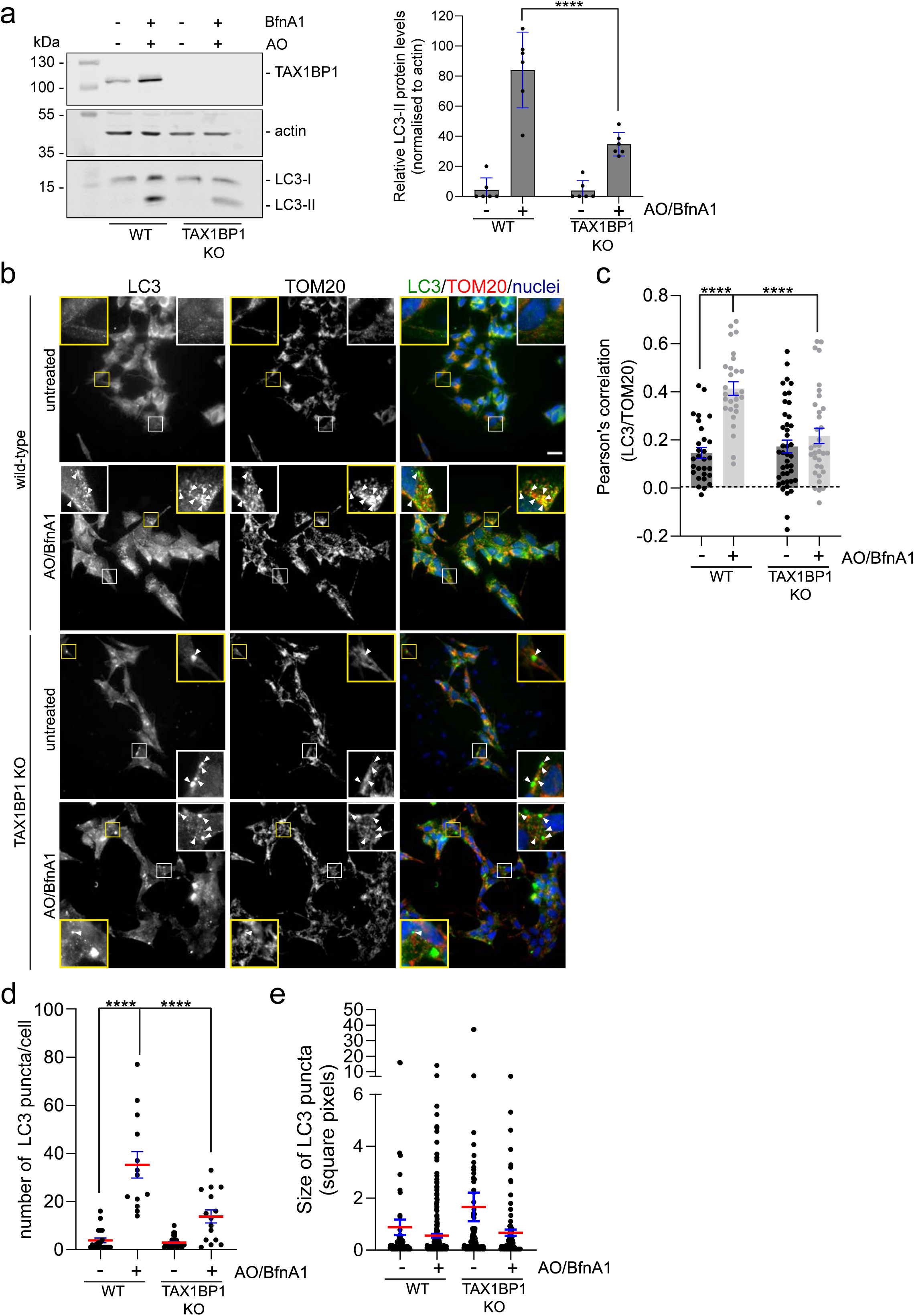
TAX1BP1 is required for autophagosome organisation and LC3 recruitment during mitophagy. (a) Western blot analysis of lysates harvested from SH-SY5Y wild-type or TAX1BP1 KO cells either left untreated or treated with AO + 100 nM Bafilomycin A1 for 6 hours. Membrane was probed with antibodies against TAX1BP1, LC3 and Actin. The levels of LC3-II were quantified and normalised to the actin loading control and presented as a relative LC3-II value. Bars represent the mean from 6 independent experiments, with each dot representing individual biological replicates. A two-way ANOVA followed by Tukey’s multiple comparison test was applied and error bars represent SD. (b) SH-SY5Y wild-type or TAX1BP1 KO cells were left untreated or treated with AO + BfnA1 for 6 hours prior to processing for immunofluorescence microscopy. Cells were immunostained for LC3 (green), TOM20 (red), and nuclei were labelled with Hoechst (blue). Arrowheads indicate regions of LC3 recruitment to TOM20 positive mitochondria. (c) Pearson’s correlation coefficient were calculated between LC3 and TOM20 signals to acquire a measure of colocalisation between groups. Each data point indicates a single cell and bar represents the mean. Data is compiled from 3 independent biological replicates, with the error bars representing SEM. (d) The number of LC3 puncta were calculated per cell for each group from immunofluorescence imaging. Each data point represents 1 individual cell and the red bar indicates the mean. Data is acquired from 3 independent biological replicates. (e) The size of LC3 spots were calculated from each cell (represented by individual data points) based on pixel area. The red bar represents the mean and data was compiled from 3 independent biological replicates (4-17 individual cells/condition for each biological replicate). A two-way ANOVA followed by Tukey’s multiple comparison test was applied and error bars represent SEM for (d) and (e). Scale bar = 20 µm. ****p<0.0001

We next evaluated autophagosome recruitment to mitochondria by immunofluorescence microscopy, measuring LC3 puncta and the extent of LC3 localisation to mitochondria in wild-type and TAX1BP1 KO cells. These data revealed there was a lower level of LC3 colocalisation with the mitochondrial marker Tom20 following AO-induced damage (Figure 3 b-c). In addition, the TAX1BP1 KO cells exhibited a reduced number of LC3 positive puncta, as a measure of autophagosome number, either in response to AO alone or following treatment with AO in the presence of Bafilomycin A1 (Figure 3 b, d; Supplementary Figure 2 c, d). Although there are indications that the size of the LC3 puncta present in TAX1BP1 KO cells at steady state are increased, suggesting defective autophagosome formation, these data remain statistically unchanged from wild-type (Figure 3 b, e). Furthermore, TAX1BP1 KO cells exhibit elevated levels of p62 puncta following AO-induced damage as well as following treatment with AO in the presence of Bafilomycin A1 (Supplementary Figure 2 e, f), suggesting accumulation of early markers of autophagy as a result of altered mitophagic flux. These data collectively suggest that TAX1BP1 is required for autophagosome formation and recruitment to damaged mitochondria, indicating loss of TAX1BP1 negatively impacts mitophagosome dynamics.

## Discussion

Resolving the contribution of individual autophagy receptors during mitophagy is key to elucidating the precise mechanisms required to maintain a healthy mitochondrial network. However, defining their individual contribution has provided challenges due to their high level of functional redundancy as well as their subcellular mitochondrial association requiring spatial and temporal regulation. In addition, the mechanisms driving their cargo selection and role in mitophagosome initiation may vary depending on the cellular or tissue context (25). In this study we therefore aimed to investigate and define the requirements for the autophagy receptor TAX1BP1 whose full role during mitophagy has remained elusive. The results herein indicate that TAX1BP1 is heavily recruited to damaged mitochondria, more so than a well characterised mitophagy receptor optineurin, which is more pronounced when autophagy is non-functional following Atg5 knockout. In addition, TAX1BP1 KO cells exhibit a severe defect in whole mitochondrial turnover following mitochondrial damage and these cells have elevated levels of phosphorylated ubiquitin at steady state, indicating a defect in PINK1-Parkin mediated mitophagy. Finally, loss of TAX1BP1 leads to decreased levels of LC3-positive mitochondria following insult as well as altered LC3 dynamics, indicative of a requirement for TAX1BP1 in mediating autophagosome capture of mitochondria. Collectively our data indicate that TAX1BP1 may have a prominent role in the mitophagic process in the context of physiological levels of Parkin.

Previous reports indicate that TAX1BP1 only plays a supporting role in Parkin-dependent mitophagy, while NDP52 and optineurin are the dominant autophagy receptors (7). Further studies have also suggested optineurin to be actively recruited to damaged mitochondria and essential for LC3 recruitment during mitophagy (8). However, the results from these studies are likely complicated by the use of a Parkin overexpression model, whereby the Parkin-dependent pathway becomes the dominant mitoQC mechanism following chemical induced damage, suppressing the highly balanced and complex quality control network in cells exhibiting physiological levels of Parkin. Interestingly, it has recently been shown that when TAX1BP1 is the lone autophagy receptor it is capable of promoting mitophagy (15), suggesting this particular receptor is sufficient to ensure Parkin-dependent mitochondrial turnover. However, these individual autophagy receptors, such as NDP52, TAX1BP1, p62, and optineurin, likely work independently in close proximity at the mitochondrial membrane to identify ubiquitylated cargo during mitophagy (26), and their individual association and sub-organelle location may be influenced by the ubiquitin density or the chain type. They will also likely have specific functions during the process. For example, optineurin’s spatial recruitment around mitochondria is distinct from p62 (8) likely due to p62’s discrete function in mediating mitochondrial clustering rather than mitophagy (27, 28).

Our data suggest that in the absence of TAX1BP1 there is an elevated accumulation and recruitment of p62 to autophagic structures following mitochondrial damage, suggesting a cellular attempt for compensation amongst autophagy receptors. However, our results also indicate, despite this p62 compensatory recruitment, it is unable to functionally replace TAX1BP1 since TAX1BP1 KO cells exhibit defects in mitochondrial turnover, while p62 KO cells have no turnover defect. These data however do support the idea that loss of TAX1BP1 is required for mitophagic progression, and its loss leads to an accumulation of early markers, such as p62, on mitochondria. TAX1BP1 additionally acts as an aggrephagy receptor, mediating the recognition and autophagic capture of proteotoxic aggregates (12, 29). Studies evaluating proteotoxic proteins such as Tau, show its excessive ubiquitylation in a pathogenic context recruits p62 which masks the ability of TAX1BP1 to be recruited to mediate aggrephagy (30), thus indicating a complex inter-relationship between different autophagy receptors.

The efficient functioning of mitochondria coupled to fully effective mitochondrial quality control requires the contributions of multiple, unique autophagy receptors during mitophagy. In this study, loss of TAX1BP1 and the resulting negative impact on Parkin-mediated mitophagy leads to alterations in the mitochondrial network which is suggestive of increased fragmentation, however our data does not indicate any significant impacts on ATP production. The minimal impact on mitochondrial function here may be the result of compensatory pathways, such as mitochondrial derived vesicles or ubiquitin-independent mitophagy pathways, which replace the loss of ubiquitin-dependent mitophagy to some extent (6). The degree of mitochondrial dysfunction as a result of individual autophagy receptor loss is likely dependent on cell and tissue context. Understanding the functional interplay between different mitoQC pathways and the contributions of individual mitophagy receptors to cell health will be critical to enable efficient therapeutic development for mitochondrial-related pathologies such as Parkinson’s.

## Acknowledgements

CLC was funded by a PhD studentship from Wessex Medical Research Trust. We would like to thank Dr Mark Willett and the Imaging and Microscopy Centre in the School of Biological Sciences for advice on image analysis.

## Author contributions

CLC designed and performed a majority of the experiments, analysed data, and edited manuscript. MCB contributed to experimental data gathering and analysis. DAT conceptualised and supervised study, designed experiments, and wrote manuscript.

## Data Availability

Raw data may be made available upon reasonable request to the corresponding author.

