## Supplementary Data for "TAX1BP1 is required for effective mitophagy"

### Supplementary Figure 1

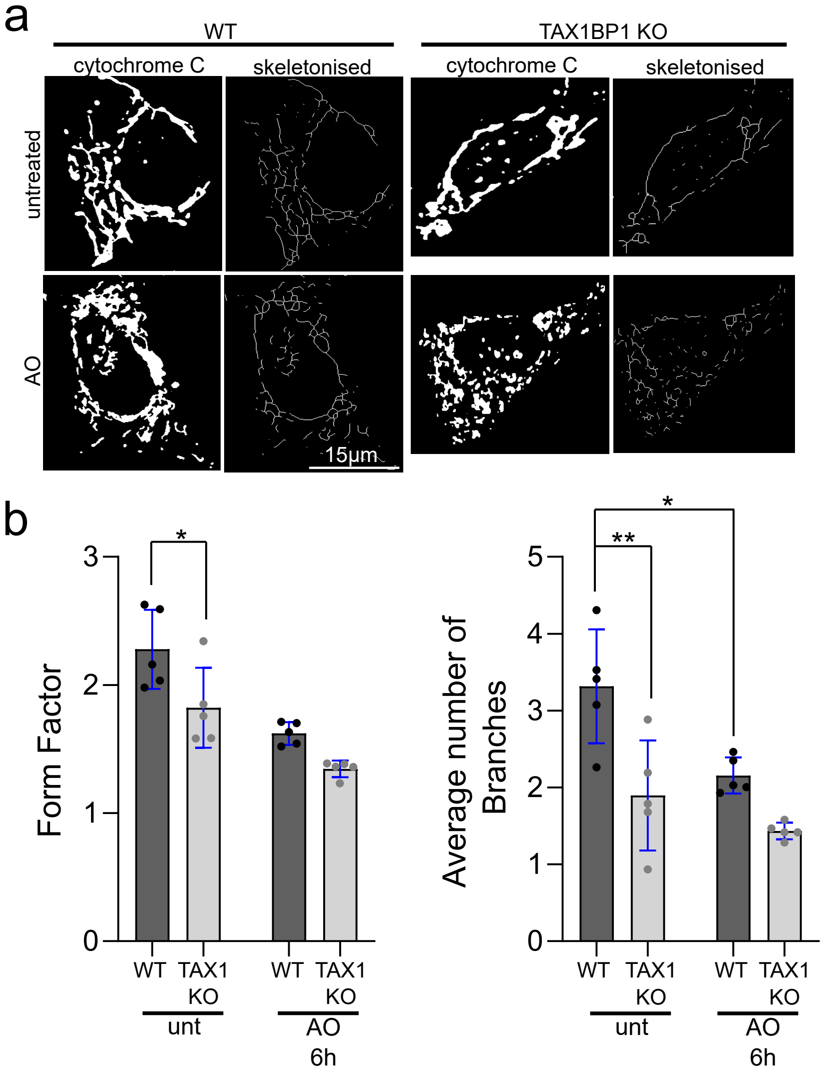


**Supplementary Figure 1. TAX1BP1 KO cells exhibit altered mitochondrial morphology.** (a) SH-SY5Y wild-type (WT; empty vector control) or TAX1BP1 (TAX1) KO cells were left untreated or treated with AO for 6 hours prior to immunostaining for cytochrome C. Images represent cytochrome C staining post-processing or skeletonised mitochondrial network. Scale bar = 15 µm. (b) Image quantification of mitochondrial network staining, which represents the calculated mitochondrial network form factor or the average number of branches per mitochondrion. Bar represents the mean from 5 independent experiments, each comprising of 10 individual cells. A two-way ANOVA followed by Tukey’s multiple comparison test was applied and error bars represent SD. *$p < 0.05$, ** $p < 0.01$.

### Supplementary Figure 2

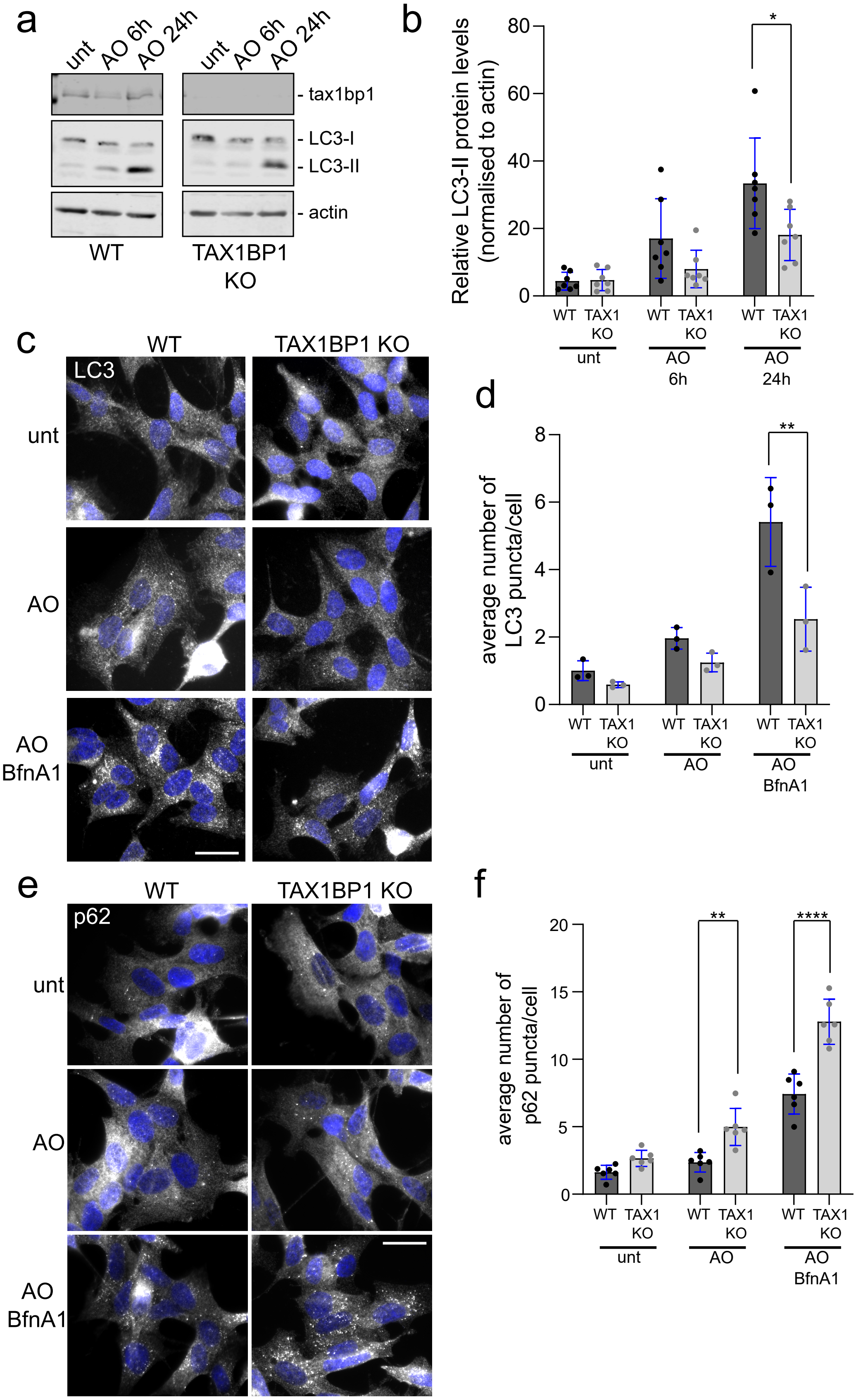


**Supplementary Figure 2. Loss of TAX1BP1 leads to a decrease in AO-induced autophagosomes and an increase in p62 puncta. (**a) Cell lysates were harvested from SH-SY5Y wild-type (empty vector control) or TAX1BP1 (TAX1) KO cells left untreated (unt) or treated with AO for 6 or 24 hours. Lysates were analysed by Western blot and immunoprobed with antibodies against TAX1BP1, LC3, or actin. (b) LC3-II levels were quantified and normalised to the actin loading control. Bars represent the mean from 5 independent biological replicates, indicated by individual dots. (c) SH-SY5Y wild-type and TAX1BP1 KO cells untreated, treated with AO alone, or AO in combination with BafilomycinA1 (BfnA1) for 2 hours were processed for immunofluorescence microscopy and immunostained for LC3 (grey) and nuclei labelled with Hoechst (blue). (d) LC3 puncta were quantified and represented as the average number of LC3 puncta per cell. Bars represent the mean from 3 independent biological replicates. At least 100 cells/group were measured for each biological replicate. (e) SH-SY5Y wild-type and TAX1BP1 KO cells untreated, treated with AO alone, or AO in combination with BafilomycinA1 (BfnA1) for 2 hours were processed for immunofluorescence microscopy and immunostained for p62 (grey) and nuclei labelled with Hoechst (blue). (f) p62 puncta were quantified and represented as the average number of p62 puncta per cell. Bars represent the mean from 6 independent biological replicates. At least 100 cells/group were measured for each biological replicate. For quantitative data, a two-way ANOVA followed by Tukey’s multiple comparison test was applied and error bars represent SD. Scale bar = 20 µm. * $p<0.05$; ** $p<0.01$; **** $p<0.0001$.
